# Caliburn codec enables practical gigabyte-scale DNA data storage

**DOI:** 10.64898/2026.12.01.770450

**Authors:** Jingcheng Zhang, Xian Yu, Can Li, Lei Chen, Qiang Ma, Yekai Zhou, Daniil Ten, Minggao He, Zhenxian Zheng, Ruibang Luo

**Affiliations:** School of Computing and Data Science, The University of Hong Kong, Hong Kong SAR, China; Department of Electrical and Electronic Engineering, The University of Hong Kong, Hong Kong SAR, China; Institute of Artificial Intelligence, Shenzhen University of Advanced Technology, Shenzhen, China

## Abstract

DNA has emerged as a promising archival storage medium for its high information density and durability. Realizing this potential requires scaling DNA storage to gigabyte-scale archives and beyond. However, maintaining reliable error correction and lossless archive reconstruction becomes increasingly challenging as archive size increases. Here we present Caliburn, a DNA storage codec designed for practical gigabyte-scale archives. We identify the decline in address recovery precision with growing archive size as a key bottleneck. To overcome this limitation, Caliburn introduces address-prioritized unequal error protection. At an overall error rate of 10%, this strategy reduces the address misassignment rate to 0.0002% for gigabyte-scale archives, which is more than 9,000-fold lower than the payload mistaken rate. Under these conditions, with 1x coverage and 1% sequence loss, simulations show that Caliburn achieves lossless reconstruction of a 4-GB archive within 6 hours on a personal computer. In our benchmark, Caliburn reliably recovered archives over 60-fold larger than those recovered by existing codecs. By maintaining stable error-correction performance from kilobyte to gigabyte scales, Caliburn shows that prioritizing address reliability over uniform error protection is key to scalable DNA storage.

## Introduction

DNA is well suited to long-term archival data storage. It can store up to six orders of magnitude more information per unit mass than magnetic tape ^1^. Once synthesized, DNA molecules can remain stable for millennia under appropriate storage conditions ^2^, with little maintenance ^3^. However, DNA molecules accumulate damage during long-term storage ^4^, which can lead to substitutions, insertions and deletions during sequencing ^5^. Entire DNA sequences can also be lost during storage or become unrecoverable during readout ^5^. These challenges have motivated the development of robust codecs to correct DNA-specific errors, with the aim of lossless recovery.

DNA storage codecs have made major progress in handling such errors. Consensus reconstruction ^1, 6, 7, 8^ across multiple reads is often used to improve sequence reliability. Conventional error-correcting codes, including Reed–Solomon (RS) ^2, 9, 10, 11^ and low-density parity-check (LDPC) codes ^12^, have been employed to correct substitutions in DNA storage. Arithmetic coding ^13^ and stack algorithms ^14, 15^ have also been explored to address insertions and deletions. Blockchain-inspired proof-of-work schemes ^16^ have further enabled single-sequence error correction at error rates of up to 20%. Other representative strategies include DNA StairLoop ^17^, which is suited to parallel processing, and DNA-MGC+ ^18^ for low-redundancy guess-and-check decoding.

Despite recent progress in error correction, codec reliability across archive sizes remains poorly understood. Systematic evaluations ^2, 11, 13, 14, 15, 16^ have largely focused on kilobyte-scale files. Larger-scale demonstrations ^8, 18, 19^ often rely on consensus reconstruction across multiple reads to mitigate errors; they establish feasibility but do not stress-test codec performance under archival conditions. Digital twins ^5^ have also been used to characterize DNA-specific error distributions in existing datasets, yet how the long tail of the error distribution affects decoding reliability as archive size grows remains unclear. In gigabyte-scale archives containing billions of sequences, heavily damaged sequences in this error tail can trigger inner-code failures that overwhelm the correction capacity of an outer code.

More broadly, scaling from kilobytes to gigabytes is not simply a matter of repeating small-file recovery millions of times. Instead, it changes the nature of the decoding problem. During readout, the decoder does not know the original address (i.e., index of the data slot) of each DNA sequence. It must recover both the payload (i.e., the encoded data of a slot) and the original address, and then assign each decoded payload to its corresponding data slot. As the archive grows, the number of candidate addresses increases by orders of magnitude, which raises the risk of address misassignment. Thus, even when payload recovery remains robust, address misassignments can prevent lossless reconstruction of the entire archive.

In this study, we present Caliburn, a DNA storage codec designed for practical gigabyte-scale archives. Caliburn adopts address-prioritized unequal error protection (UEP) to protect address information more strongly than payload data. At an overall error rate of 10%, this strategy keeps the address misassignment rate below 0.001% across archive sizes from 1 KB to 4 GB and stabilizes it at about 0.0002% for gigabyte-scale archives, which is more than 9,000-fold lower than the payload mistaken rate. The few remaining misassignments can then be corrected by the Reed–Solomon (RS) outer code. Under these conditions, Caliburn achieves lossless reconstruction of a 4-GB archive with 1× coverage and 1% sequence loss in about 6 hours on a personal computer, requiring only 4.90 GB of peak memory, while the best-performing alternative recovered at most 64 MB. These results demonstrate the feasibility of gigabyte-scale DNA storage and show that maintaining address reliability across archive scales is an essential requirement for practical DNA storage systems.

## Results

### Overview of the Caliburn codec system

**Figure 1a** illustrates the workflow of DNA-based digital information storage. To reconstruct the original archive, the decoder needs to perform two tasks: payload recovery and address recovery. Payload recovery restores the encoded data, while address recovery determines the correct data slot for each sequence. As illustrated in **Figure 2a–b**, payload decoding errors can typically be corrected by the outer error-correction code if the address is correctly recovered. In contrast, an address misassignment leaves the correct data slot unfilled while occupying an incorrect slot. Such mistakes can be more damaging than payload decoding errors. Increasing archive size can reduce address recovery precision and tolerance for address misassignments in existing codecs (**Figure 2c–h**). This decline increases the risk of failing to reconstruct the entire archive.

**Figure 1.**
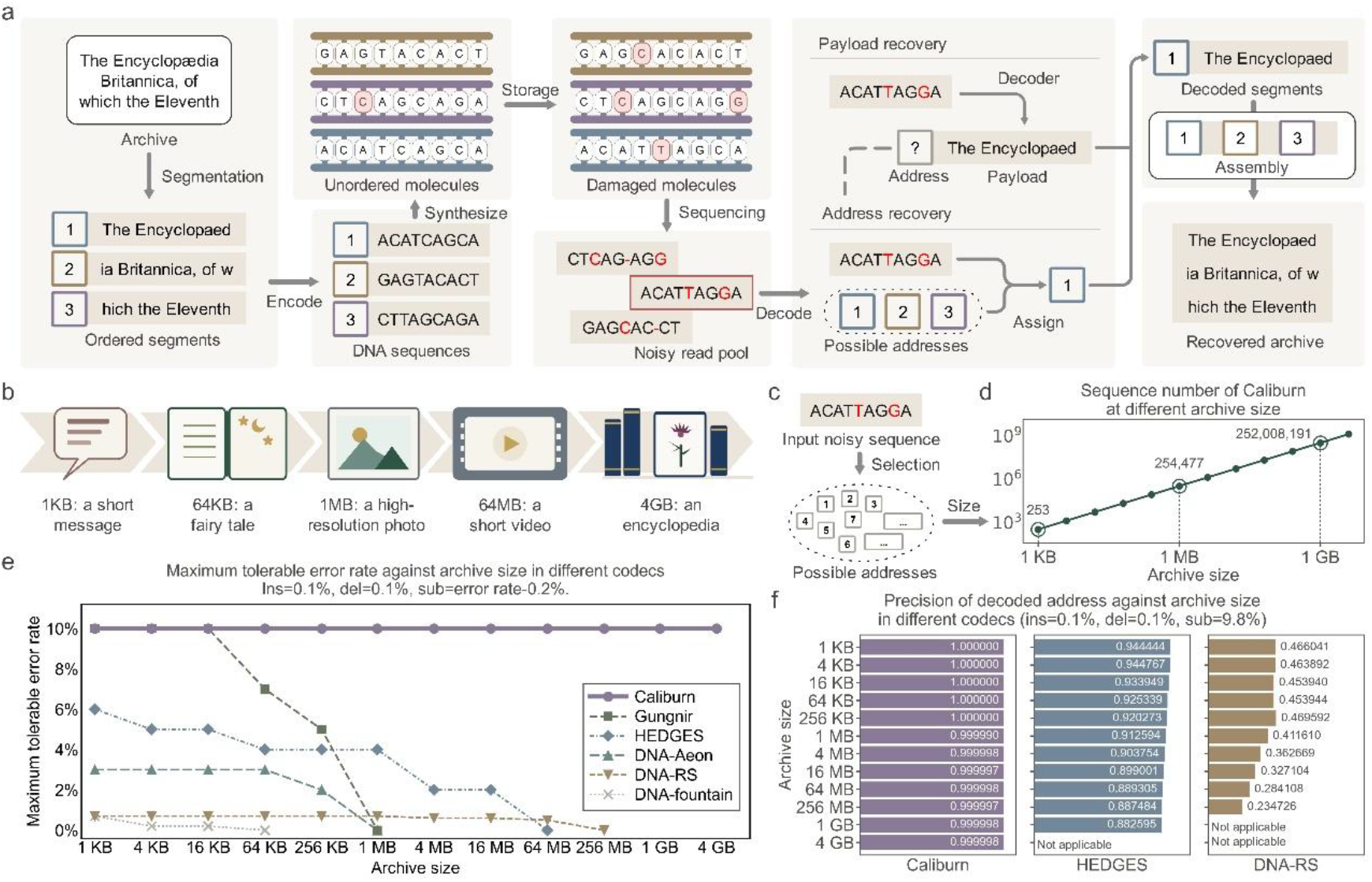
Overview of Caliburn DNA storage and performance across archive sizes. (a) An overview of the DNA data storage pipeline. Input data are partitioned into segments of a predefined length, each encoded as a DNA sequence and synthesized into DNA molecules. The molecules are stored in an unordered DNA pool, with no physical ordering corresponding to the original data. During readout, the decoder recovers each data segment from noisy sequencing reads and assigns it to its original position. Once all segments have been recovered and correctly ordered, they are reassembled to reconstruct the original archive. (b) Examples of digital files spanning a range of sizes. (c) A demonstration of address recovery by selecting the correct address from all possible addresses. (d) The number of DNA sequences encoded by Caliburn increases with archive size. (e) A comparison of the maximum tolerable error rates across different codecs as a function of archive size, when requiring the archive to be fully recovered. The maximum overall error rate tested was 10%. (f) A comparison of address decoding precision across different codecs. For DNA-RS, “Not applicable” indicates that the archive size exceeded the codec’s encoding capacity. For HEDGES, it indicates that the available computational resources were exhausted. In e–f, insertion and deletion rates are each fixed at 0.1%, with substitutions accounting for the remaining errors.

**Figure 2.**
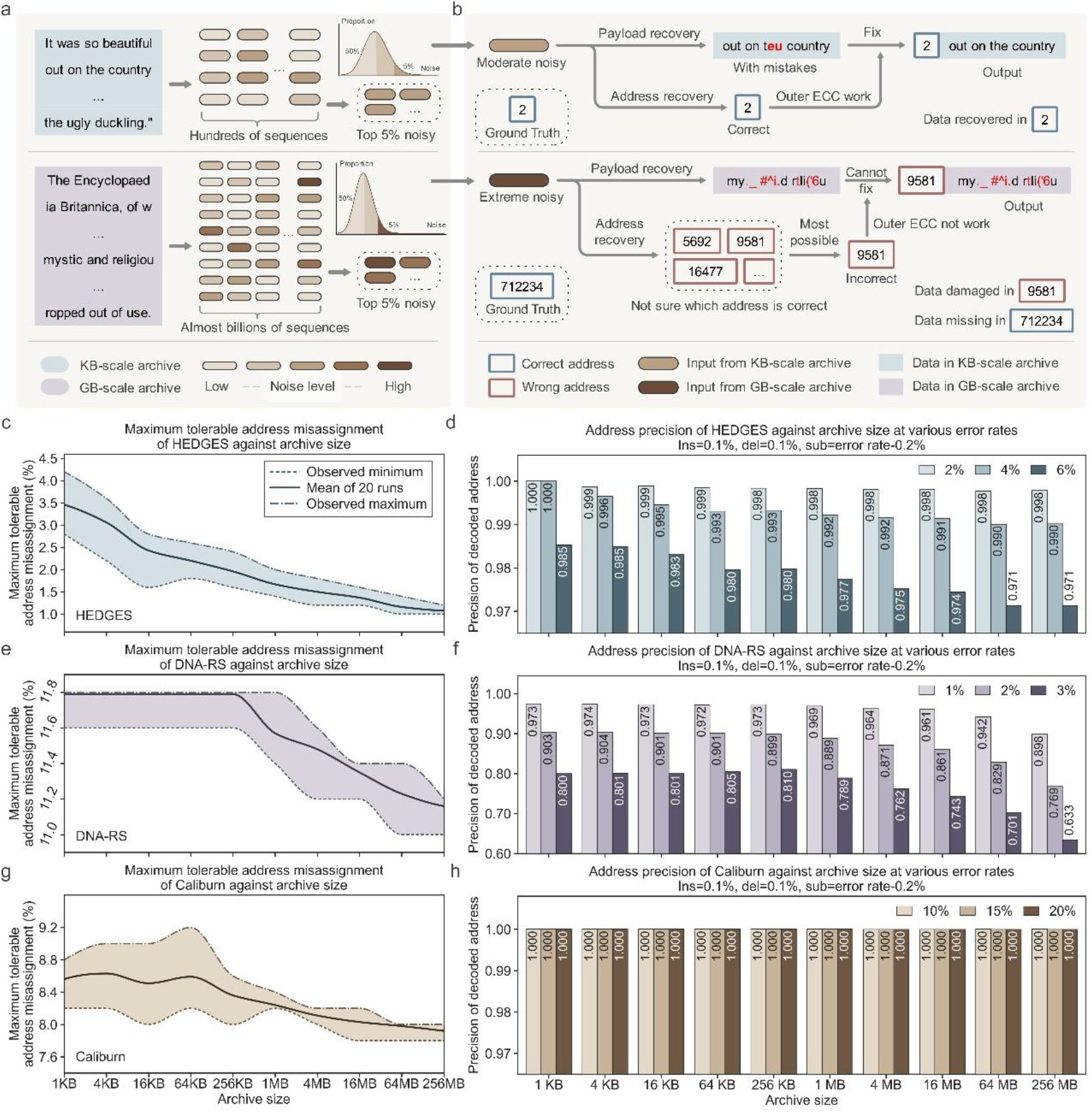
Effects of archive size on address recovery and error tolerance. (a) An illustration of the noise distribution among sequences generated from kilobyte- and gigabyte-scale archives. Darker colors indicate higher noise levels. Although the overall error rates are identical, the noise distributions differ. The noisiest 5% of sequences in gigabyte-scale archives are more difficult to decode than their kilobyte-scale counterparts. These sequences in the high-noise tail are more likely to cause decoding mistakes. (b) An illustration of how address recovery affects archive reconstruction. If the correct address is selected, only payload mistakes remain, which can be corrected by the outer error-correction code. If an incorrect address is selected, the decoded data are placed in an incorrect slot. This corrupts data in that slot and leaves data missing from the correct slot. (c) The maximum tolerable address misassignment rate of HEDGES across archive sizes. (d) Address decoding precision of HEDGES across archive sizes at total error rates of 2%, 4% and 6%. (e) The maximum tolerable address misassignment rate of DNA-RS across archive sizes. (f) Address decoding precision of DNA-RS across archive sizes at total error rates of 1%, 2% and 3%. (g) The maximum tolerable address misassignment rate of Caliburn across archive sizes. (h) Address decoding precision of Caliburn across archive sizes at total error rates of 10%, 15% and 20%. In c, e, g, solid lines show the means across 20 runs, and shaded regions span the observed minima and maxima across those runs. In d, f, h, insertion and deletion rates are each fixed at 0.1%, with substitutions accounting for the remaining errors.

These observations show that reliable recovery of gigabyte-scale archives remains a challenge even for codecs that perform well at the kilobyte scale. To address this challenge, we designed Caliburn around a central principle: unreliable sequence recovery should not lead to address misassignment. Guided by this principle, Caliburn recovers the address as early as possible during decoding and validates it through hash checks (**Figure 3a–c**). From this point onward, every decoded bit involves a repeated check of address correctness. If the address remains uncertain, the decoder rejects the result rather than risking a misassignment. This address-prioritized UEP enables near-error-free address recovery even as archive size and error rate increase. Caliburn thus maintains error-correction performance at the gigabyte scale comparable to that at the kilobyte scale.

**Figure 3.**
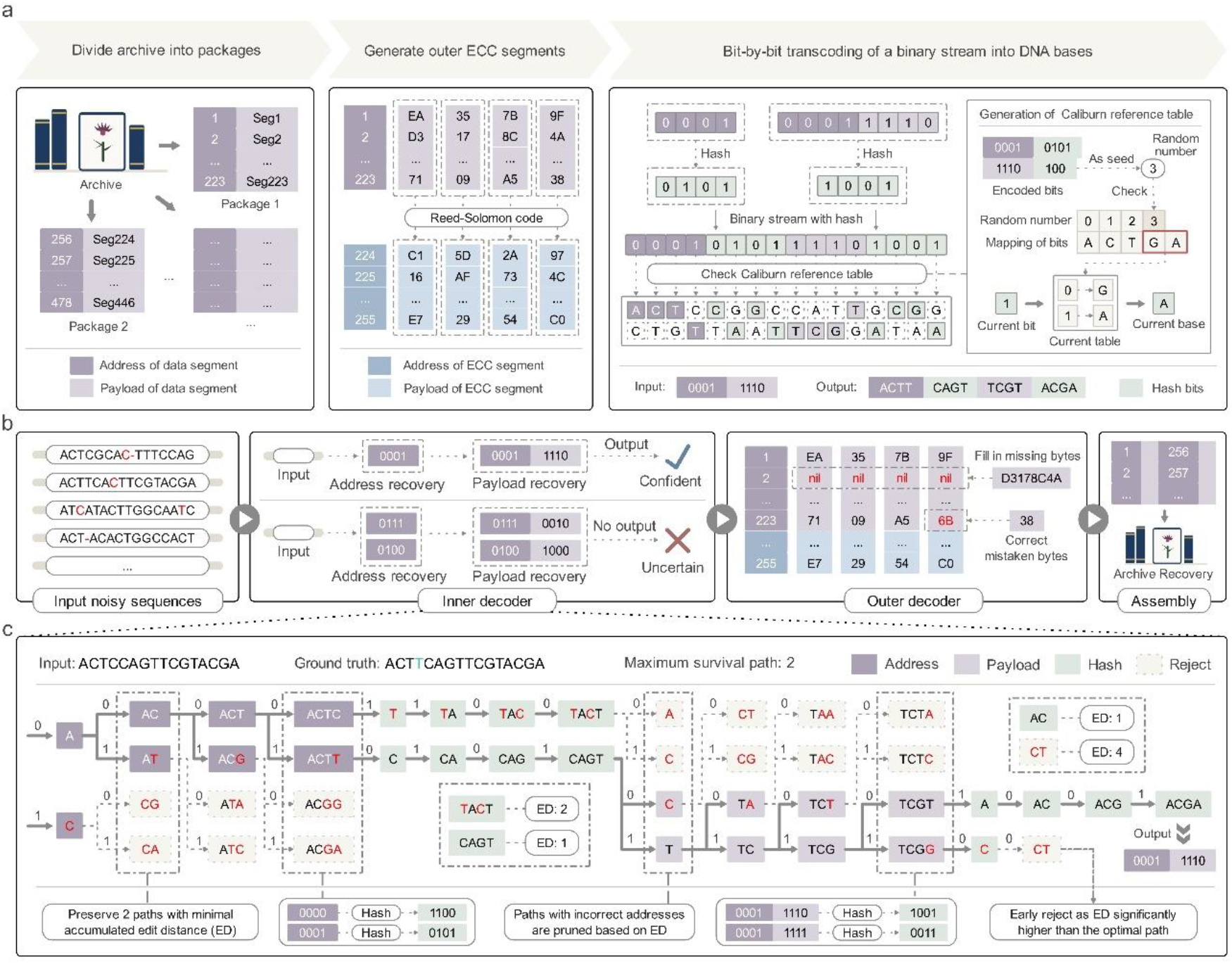
Encoding and decoding workflows of Caliburn. (a) An illustration of the Caliburn encoding workflow. The archive is divided into packages containing multiple data segments. Within each package, error-correction segments are generated using a Reed–Solomon outer code to provide redundancy for archive recovery. The inner code combines each segment’s address, payload and hash bits into a binary stream. These bits are then mapped to DNA nucleotides based on the Caliburn reference table. (b) An illustration of the Caliburn decoding workflow. The inner decoder recovers addresses and payloads from noisy DNA sequences. Results with confident address recovery are retained, whereas those with ambiguous addresses are discarded. The outer decoder then fills missing data slots and corrects remaining payload mistakes. The recovered segments are assembled to reconstruct the original archive. (c) Details of the Caliburn inner-code decoding process. The process starts from a noisy input sequence. At the first bit, the decoder considers two initial paths corresponding to bits 0 and 1. Each path is then extended bit by bit using the Caliburn reference table, and the predicted nucleotides are compared with the corresponding input region. At each step, candidate paths are ranked by their accumulated edit distance (ED), and only those with the smallest EDs are retained. Unlike address and payload bits, hash bits are calculated from the preceding data bits. Therefore, each path has only one possible extension at each position within a hash region. The search continues until all surviving paths have been fully extended. Only paths whose EDs remain within a preset threshold are retained for output.

### Necessary conditions for an archival codec

Diverse coding strategies have enabled reliable recovery of kilobyte-scale DNA archives. However, as archive size increases to gigabytes, the number of DNA sequences grows from hundreds to near billions (**Figure 1b–d**). Whether these strategies remain effective at such scales is unclear. To answer this, we benchmarked existing codecs across different archive sizes. We then sought to identify the common requirements for reliable archival recovery.

We evaluated five commonly used codecs: DNA-fountain ^9^, DNA-RS ^11^, DNA-Aeon ^13^, HEDGES ^14^ and Gungnir ^16^. All codecs followed the same sequence constraints. A codec is considered successful only when the recovered archive is byte-for-byte identical to the original file. Homopolymer runs were limited to three bases, and GC content was restricted to 40–60% (if applicable). Sequence lengths were kept comparable across codecs (**Supplementary Note 1**). The maximum net information density of Caliburn decreases from 0.44 bit/base for a 1-KB archive to 0.29 bit/base for a 4-GB archive, because larger archives require more address bits. To ensure a consistent encoding scheme, we used the 4-GB configuration for all archive sizes in this section. To simulate archival conditions, insertion and deletion rates were fixed at 0.1% each. The substitution rate was increased to vary the overall error rate. The maximum overall error rate was set to 10%. As in ^13, 14, 16^, sequencing depth was fixed at 1×, with only one copy available for each DNA sequence. All tests were performed on a personal computer equipped with an Intel Core Ultra 7 270K Plus CPU and 64 GB of RAM. For the archive-recovery benchmark shown in **Figure 1e–f**, we imposed a 24-hour decoding time limit. Any run exceeding this limit was considered computationally infeasible.

**Figure 1e** illustrates the maximum tolerable error rates of existing codecs across different archive sizes. All five codecs showed declining performance as archive size increased. DNA-fountain, DNA-Aeon and Gungnir achieved lossless recovery only at the kilobyte scale and failed at the megabyte scale. DNA-fountain was limited by the error-correction capability of its inner code, whereas DNA-Aeon and Gungnir were constrained by computational resources. In contrast, HEDGES and DNA-RS retained error-correction capability up to 16 MB and 64 MB, respectively. However, their address recovery precision declined as archive size increased (**Figure 1f**). This decline ultimately prevented lossless reconstruction of larger archives.

We further examined HEDGES and DNA-RS, the two codecs that support megabyte-scale archives, to identify common design characteristics. To isolate the impact of address misassignments, we assumed perfect payload recovery and introduced address misassignments as the only source of decoding mistakes. This allowed us to assess how the expanding address space affects their tolerance to address misassignments.

As shown in **Figure 2c**, HEDGES tolerates up to 2.8% address misassignments in a 1-KB archive, but fails when the rate exceeds 1% at 256 MB. Consistent with this decline, at a 4% overall error rate, the address precision of HEDGES drops from 100% at 1 KB to 99.0% at 256 MB (**Figure 2d**). This means that the HEDGES outer code has to devote its entire correction capacity to address misassignments, leaving payload mistakes uncorrected. In contrast, DNA-RS maintains stable tolerance to address misassignments across archive sizes (**Figure 2e**). However, at a 1% overall error rate, its address precision drops from 97.3% at 1 KB to 89.8% at 256 MB (**Figure 2f**). This nearly fourfold increase in the address misassignment rate limits lossless archive reconstruction.

These observations reveal three necessary conditions for an archival codec. First, the inner code should maintain a low and stable address misassignment rate across different archive sizes. Otherwise, overall error-correction performance can decline as archive size increases. Second, an outer code is necessary. Errors are distributed unevenly across sequences, and some sequences may accumulate more errors than others (**Figure 2a**). The inner code may fail to decode these sequences or require excessive computational resources to recover them, as observed with Gungnir. The outer code provides additional redundancy, allowing the archive to tolerate some sequence-level decoding failures without data loss. Third, the archive should be divided into appropriately sized packages, each protected independently by an outer code. Without partitioning, or when packages are too large, outer-code decoding can become computationally infeasible, as observed with DNA-Aeon. In contrast, when packages are too small, scaling to a large archive divides the data into many small independent packages. Since lossless reconstruction requires every package to succeed, local fluctuations in address misassignments are more likely to push at least one package beyond the correction capacity of its outer code, as observed with HEDGES.

### Caliburn enables lossless reconstruction of gigabyte-scale archives

Caliburn was designed based on the three principles identified in the previous section. Implementation details are provided in the Methods sections **“Encoding algorithm of Caliburn”** and **“Decoding algorithm of Caliburn”**. The encoding and decoding algorithms are illustrated in **Figure 3a** and **Figure 3b–c**, respectively. We next characterize Caliburn’s recovery performance across different archive sizes and error profiles.

As illustrated in **Figure 1e**, Caliburn tolerated an overall error rate of at least 10% across archive sizes ranging from 1 KB to 4 GB. Here the experiments were conducted under the same settings as those used in the section **“Necessary conditions for an archival codec”**. As shown in **Figure 2g**, the maximum tolerable address misassignment rate decreased slightly with increasing archive size, but remained close to 8% across the tested range. **Figure 2h** further shows that the precision of decoded addresses remained 100% (rounded to three decimal places) across overall error rates of 10–20%. This effective address protection means that the modest decrease in the maximum tolerable address misassignment rate has a negligible impact on Caliburn’s data recovery performance.

To further investigate the effectiveness of Caliburn’s address-prioritized UEP strategy, we examined the distribution of decoding mistakes across the address and payload regions. As shown in **Figure 4a**, mistaken bits were concentrated almost entirely in the payload region, with very few in the address region. **Figure 1f** further shows that, at an overall error rate of 10%, the address misassignment rate remained below 0.001% across archive sizes from 1 KB to 4 GB (1GB: 0.0002%, 4GB: 0.0002%). By comparison, payload recovery precision was about 98.1% in **Figure 4b**, corresponding to a payload mistaken rate of 1.9%. Thus, for gigabyte-scale archives, the address misassignment rate was more than 9,000-fold lower than the payload mistaken rate. This strong address protection prevents sequences from being assigned to incorrect data slots, allowing the outer code to correct residual payload mistakes without being overwhelmed by address misassignments.

**Figure 4.**
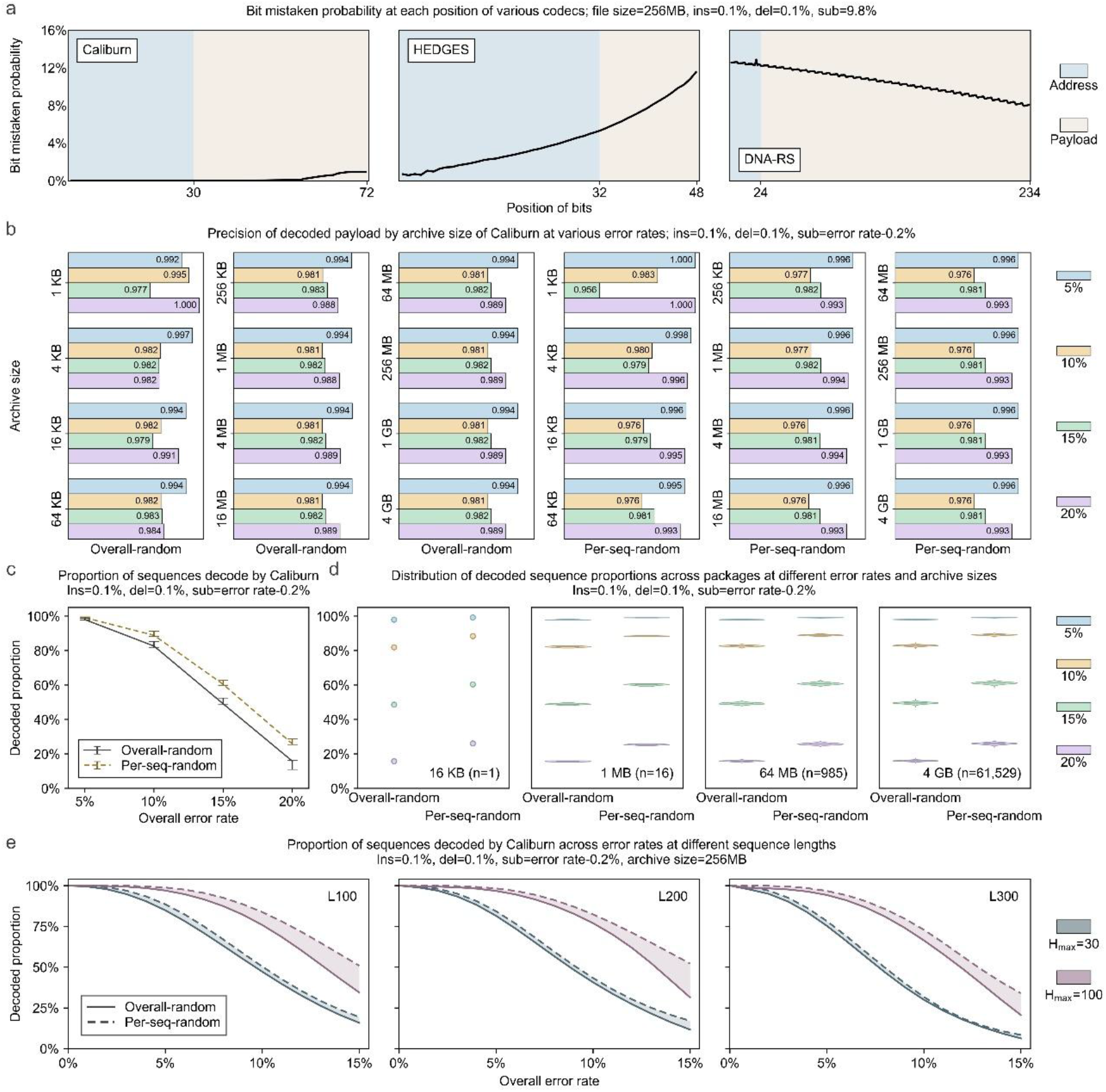
Address protection and decoding performance analysis of Caliburn. (a) Probability of decoding mistakes at different bit positions for Caliburn, HEDGES and DNA-RS. A 256-MB archive was used. Insertion, deletion and substitution rates were 0.1%, 0.1% and 9.8%, respectively. The blue region indicates the address, and the beige shading indicates the payload. (b) A comparison of payload decoding precision for Caliburn across archive sizes. (c) Proportion of sequences decoded by Caliburn across 12 archive sizes ranging from 1 KB to 4 GB, plotted as a function of the overall error rate. Lines connect the medians, and capped bars show the minimum and maximum across archive sizes. (d) Distributions of the proportion of sequences decoded within individual packages for archives at different scales. The proportion for each package was calculated as the number of decoded slots divided by the total number of slots. Horizontal lines within the violins indicate medians. The sample size *n* is the number of packages. Individual dots are shown for the 16-KB archive, which contained one package per condition. (e) Proportion of sequences decoded by Caliburn for a 256-MB archive at sequence lengths of 100, 200 and 300 nt, with configurations in **Supplementary Table 1**. The maximum number of surviving paths (*H_max_*) set to 30 or 100. Solid and dashed lines indicate the “overall-random” and “per-seq-random” profiles, respectively. Shading spans the two profiles for each *H_max_*. In b–e, insertion and deletion rates were each fixed at 0.1%, with substitutions accounting for the remaining errors. Error profiles “overall-random” and “per-seq-random” were tested.

So far, all evaluations have been conducted using the “overall-random” error profile, in which errors were randomly distributed across the archive. Consequently, individual sequences accumulated different numbers of errors. This heterogeneous distribution is relevant to archival storage, where a small fraction of sequences may accumulate more errors than the average. To assess how Caliburn corrects errors in individual sequences, we introduced a second profile, termed “per-seq-random”. Under this profile, the same number of errors was introduced into every sequence at randomly selected positions. Comparing the two profiles allowed us to evaluate how different error distributions across sequences affect Caliburn’s decoding performance.

The outer Reed–Solomon decoder was used for package reconstruction only when the inner decoder recovered a sufficient proportion of sequences in a package (threshold specified in **Methods section “Decoding algorithm of Caliburn”**). At a total error rate of 5%, the median proportion of successfully decoded sequences across 12 archive sizes was 98.0% under “overall-random” and 99.1% under “per-seq-random” (**Figure 4c**). For a given archive size, the decoded proportion varied by less than 1% across packages under either error profile (**Figure 4d**). At a 10% error rate, these proportions decreased to about 82.6% and 88.9%, with maximum across-package ranges of about 3.6% and 2.9%. At both error rates, the proportion of successfully decoded sequences varied little among packages within each archive, and the outer Reed–Solomon code had sufficient correction capacity to reconstruct every package under both error profiles.

However, at error rates of 15% and 20%, the default beam search, which retains only a limited number of surviving paths (see **Methods section “Decoding algorithm of Caliburn”**), failed to recover a sufficient proportion of sequences for package reconstruction. We further evaluated the effect of sequence length by testing sequences of 100, 200 and 300 nt. The longest sequences (300 nt) also showed a lower decoding success proportion, particularly at higher error rates (**Figure 4e**). When outer-code reconstruction requires more sequences, Caliburn allocates additional computational resources to re-decode previously rejected sequences, as described in **“Data recovery under extreme conditions with proof-of-work”**.

### Computational resource requirements of Caliburn

For small DNA archives, decoding time is unlikely to be a major bottleneck because sequencing itself can take hours or even days ^20^. However, computational demands may become substantial as archive size increases. For example, even if decoding a kilobyte-scale archive takes only a few seconds, linear scaling to a gigabyte-scale archive could require tens of days. Therefore, decoding efficiency remains an important determinant of the practical scalability of archival DNA storage. In this section, we benchmarked the runtime and memory requirements of Caliburn across a range of archive sizes. All benchmarks were performed on the personal computer described above.

We first benchmarked the computational performance of four codecs on a 4-KB archive at an overall error rate of 5%, representative of wet-laboratory experiments. Errors were introduced using both the “overall-random” and “per-seq-random” profiles. We compared Caliburn with HEDGES, DNA-Aeon and Gungnir, using the default settings and parameters of each codec (**Supplementary Note 2**). Across both error profiles, Caliburn completed decoding in about 42 milliseconds, with a peak memory consumption below 20 MB (**Figure 5a**). In contrast, the other codecs required tens to hundreds of seconds to complete decoding. Their memory requirements were also much higher, ranging from about 160 MB for HEDGES to several gigabytes for DNA-Aeon and Gungnir. Overall, Caliburn was at least 370-fold faster and used at least 9-fold less peak memory than the other codecs tested. Its runtime and memory consumption remained nearly unchanged between the two error profiles.

**Figure 5.**
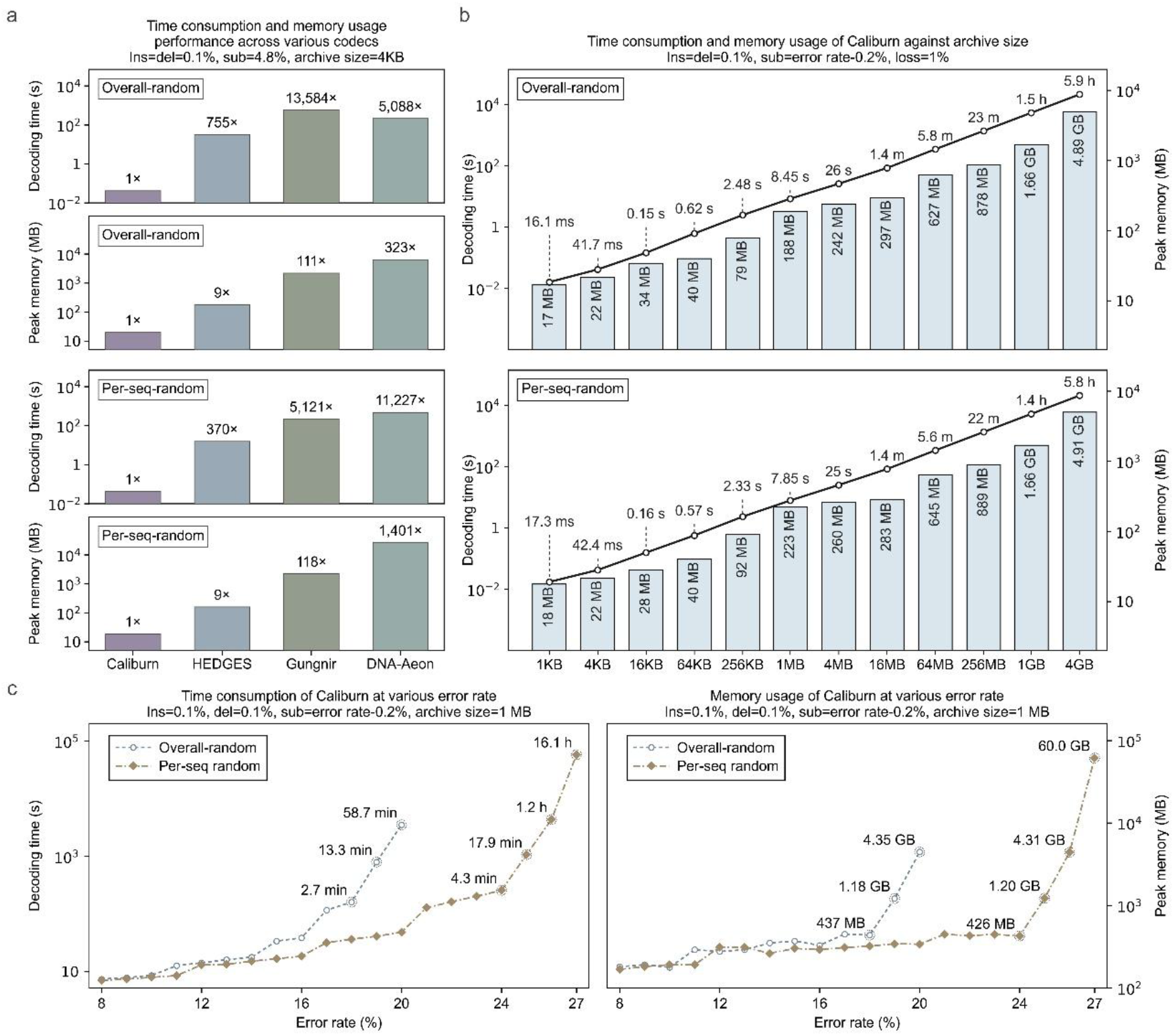
Computational efficiency and scalability among different methods. (a) Bar plots comparing decoding time and peak memory usage across HEDGES, Caliburn, DNA-Aeon and Gungnir. A 4-KB archive was used, with insertion, deletion and substitution rates of 0.1%, 0.1% and 4.8%. Numbers above the bars indicate fold differences relative to Caliburn. The four subplots have a logarithmic y-axis. (b) Decoding time and peak memory usage of Caliburn across archive sizes. Lines indicate decoding time, and bars indicate peak memory usage. A sequence loss rate of 1% was used. Both subplots have a logarithmic y-axis. (c) Line plots showing decoding time (left) and peak memory usage (right) of Caliburn across error rates. A 1-MB archive was used, with proof-of-work enabled. Both subplots have a logarithmic y-axis. In b and c, insertion and deletion rates were each fixed at 0.1%, with substitutions accounting for the remaining errors. In a–c, error profiles “overall-random” and “per-seq-random” were tested.

We next characterized the runtime and memory requirements of Caliburn across archive sizes ranging from 1 KB to 4 GB (**Figure 5b**). To approximate archival conditions, we set the substitution rate to 9.8%, the insertion and deletion rates to 0.1% each, and sequence loss to 1%. Caliburn reconstructed every archive byte-for-byte under both error profiles. Runtime increased from about 17 milliseconds for a 1-KB archive to 5.9 hours for a 4-GB archive. At larger archive sizes, runtime increased nearly linearly with archive size under both error profiles. For example, decoding a 64-MB archive took about 5.7 minutes, compared with 5.9 hours for a 4-GB archive. Peak memory consumption also increased with archive size, from about 17 MB for a 1-KB archive to 4.9 GB for a 4-GB archive. Even for a 4-GB archive, the memory requirement was only about 1.2 times the archive size. Although Caliburn caches the decoded results of every data slot in memory, the additional memory overhead remains modest.

Finally, we evaluated the computational costs associated with Caliburn’s extreme error tolerance. For these experiments, the proof-of-work option was enabled, with details provided in the section “**Data recovery under extreme conditions with proof-of-work**”. Under error profiles “overall-random” and “per-seq-random”, Caliburn achieved maximum tolerable error rates of 20% and 27% (**Figure 5c**). However, this extended error tolerance came at a substantial computational cost. For a 1-MB archive under “per-seq-random”, decoding at a 27% error rate required about 16 hours and 60 GB of peak memory. Compared with decoding at an 8% error rate under the same profile, these represent increases of about 8,250-fold in runtime and 366-fold in memory consumption. Such computational requirements would make proof-of-work decoding infeasible for gigabyte-scale archives on the current computing platform.

### Data recovery under extreme conditions with proof-of-work

At elevated error rates, Caliburn maintains high precision in address and payload recovery. However, its conservative decoding strategy may leave a substantial fraction of sequences undecoded. This can prevent complete archive reconstruction. To maintain data recoverability under such extreme conditions, Caliburn supports proof-of-work, a decoding algorithm first introduced in our previous work, Gungnir ^16^. As illustrated in **Figure 6a**, when the default Caliburn decoder fails, proof-of-work can be applied to the same pool of noisy sequences. This strategy trades computing power for decoding recall. In each successive round, the decoder explores additional possible outputs for each undecoded noisy sequence. This round-by-round search proceeds with increasing computing power until the number of filled data slots reaches the threshold required for complete archive recovery.

**Figure 6.**
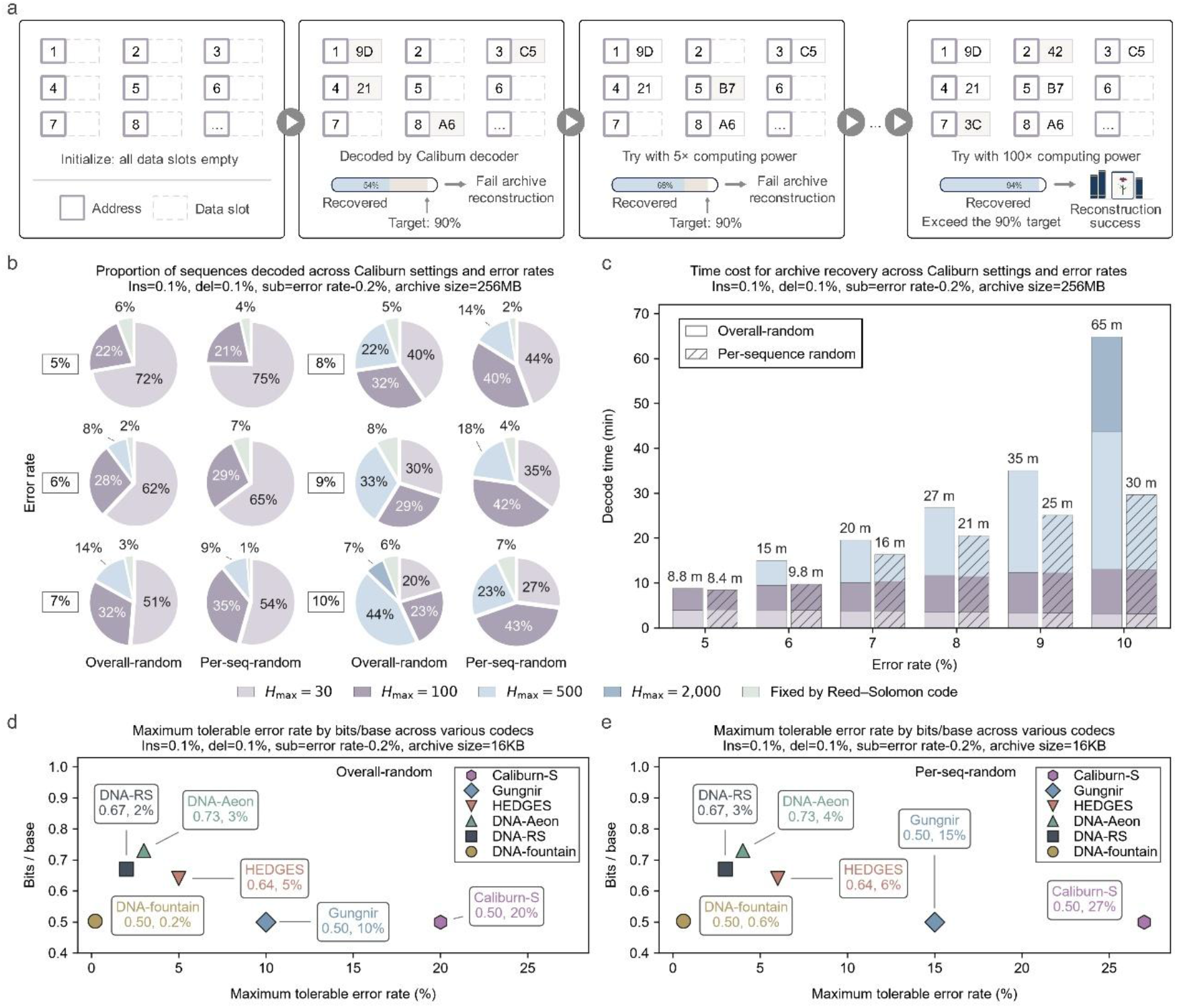
Proof-of-work decoding and error tolerance at different information densities. (a) An overview of proof-of-work in Caliburn. If the default Caliburn decoder fails to recover enough data, proof-of-work can be enabled. This strategy allows decoding to be retried with increasing computing power. The process continues until enough data slots have been recovered for archive reconstruction. (b) Pie charts showing the proportions of sequences decoded in successive proof-of-work rounds. Colors indicate rounds with the maximum number of surviving paths (*H_max_*) set to 30, 100, 500 and 2,000. (c) Stacked bar plots showing the decoding time spent in successive proof-of-work rounds across error rates. Colors indicate rounds with different *H_max_* values, as in b. In b and c, a 256-MB archive was tested. (d, e) A comparison of the maximum tolerable error rate at different information densities (bit/base) across codecs, when requiring payloads to be fully recovered. A 16-KB archive was tested. In b–e, insertion and deletion rates were each fixed at 0.1%, with substitutions accounting for the remaining errors. Error profiles “overall-random” and “per-seq-random” were tested.

In this section, we characterize the trade-off between decoding performance and computing power in proof-of-work. We conducted experiments using a 256-MB archive under both error profiles, with overall error rates ranging from 5% to 10%. We set the sequence length to 200 bases to impose a more computationally demanding decoding condition, with details in **Supplementary Note 3**. Across successive decoding rounds, *H_max_*, which defines the maximum number of hypotheses retained during decoding, was set to 30, 100, 500 and 2,000. Larger *H_max_* values allow more hypotheses to be retained, but also increase computational complexity and memory requirements. The implementation details of proof-of-work are provided in the Methods section **“Implementation of proof-of-work in Caliburn codec”**. All experiments were performed on the same personal computer described above.

In **Figure 6b**, we show how sequence recovery was distributed across decoding rounds under different error rates and error profiles. At a 5% error rate, the first round (Hmax = 30) recovered more than 70% of sequences under both error profiles. As the error rate increases, a greater proportion of sequences require larger Hmax values to yield confident decoding results. As shown in **Figure 6c**, at a 10% error rate under the “overall-random” profile, the first round recovered about 20% of sequences but accounted for only 4.7% of the total decoding time. In contrast, the fourth round (Hmax = 2,000) recovered only 7.0% of sequences, but consumed 32.6% of the total decoding time. This contrast highlights the disproportionate computational cost of decoding sequences in later rounds. At higher error rates, the increasing reliance on these rounds contributes to the sharp increase in total decoding time, consistent with the near-exponential trend observed in **Figure 5c**.

For gigabyte-scale archives, explicitly encoding address bits in each sequence is necessary for address-prioritized UEP, but this overhead consumes part of the bit budget and lowers net information density. To assess whether Caliburn can also achieve high information density and extreme error tolerance on small archives where address misassignments are less consequential, we compared the maximum error tolerance and information density across codecs on a 16-KB archive using the same computing platform. The benchmarked codecs included DNA-fountain ^9^, DNA-RS ^11^, DNA-Aeon ^13^, HEDGES ^14^ and Gungnir ^16^. For each codec, we selected parameter settings from existing benchmarks ^21^ that provided high error tolerance (**Supplementary Note 4**). For Caliburn, we used Caliburn-S, a small-archive configuration that embeds the address in the initial seed and reallocates the freed bit budget to the payload (see the Methods section **“Caliburn-S for small archives”**).

In **Figure 6d–e**, we compared the maximum tolerable error rates and net information densities of all benchmarked codec systems. Under these settings, net information densities ranged from 0.50 to 0.73 bit/base. Across both error profiles, all codecs achieved higher error tolerance under “per-seq-random” than under “overall-random”. This difference reflects the heterogeneous error distribution under the “overall-random” profile. Among the existing benchmarked codecs, Gungnir exhibited the highest error tolerance. At an information density of 0.50 bit/base, Gungnir tolerated error rates of 10% and 15% under the “overall-random” and “per-seq-random” profiles. Gungnir failed to decode at higher error rates due to insufficient computational resources. In comparison, at the same information density, Caliburn-S achieved error tolerances of 20% under “overall-random” and 27% under “per-seq-random”. These values matched those of the default Caliburn configuration (**Figure 5c**). These results demonstrate that Caliburn’s performance at the gigabyte scale does not compromise its error tolerance at small scales.

## Discussion

Much current research has focused on determining the maximum file size that a given codec can encode ^22, 23^. Here we highlight a different challenge. A codec’s error-correction capability at the kilobyte scale is not necessarily maintained in larger archives. We attribute this decline to inaccurate address recovery as archive size increases. Based on this insight, we developed Caliburn for gigabyte-scale DNA data storage. Through address-prioritized UEP, Caliburn achieves an address misassignment rate more than 9,000-fold lower than its payload mistaken rate. Caliburn applies an outer Reed–Solomon code independently to each data package to recover data when some sequences are missing or too damaged to decode. These strong protections enable Caliburn to achieve lossless reconstruction of archives of up to 4 GB at an overall error rate of 10%. Our evaluations primarily focused on low-indel conditions, as substitutions are the predominant errors expected to accumulate during archival storage ^5^. Noteworthy, Caliburn also maintained similar recovery performance under conditions with elevated insertion and deletion rates. Caliburn inherits the proof-of-work strategy from Gungnir ^16^ as a last resort for decoding. The indel tolerance of this strategy has previously been demonstrated.

In archival storage, moderate retrieval latency is acceptable, provided that data throughput is sufficient. For DNA-based archival storage to be competitive with existing archival services, a data retrieval throughput of about 1 GB/s would be required ^24^. At an overall error rate of 10%, Caliburn achieved a software decoding throughput of 0.19 MB/s. This remains about 3.7 orders of magnitude below the target. Nevertheless, this benchmark was run on a single personal computer. Because Caliburn performs inner-code decoding independently for each sequence and outer-code decoding independently for each package, the workflow is well suited to parallelization across multi-core clusters, graphics processing units or dedicated hardware accelerators to close this throughput gap in archival deployments.

Constrained by available computational resources, our archive-recovery evaluation was limited to 4 GB, while stress tests of proof-of-work under extreme error conditions were limited to 1 MB. Nevertheless, across the archive sizes evaluated, address and payload recovery precision remained stable. Even in gigabyte-scale archives, the proportions of decoded sequences varied little across packages. These results suggest that Caliburn can maintain stable recovery performance as archive size increases. Future work will extend archive-recovery evaluations to the terabyte scale (and proof-of-work evaluations to the gigabyte scale) and beyond to further explore the scalability limits of Caliburn.

In our previous work, Gungnir ^16^, we introduced proof-of-work as a means to recover data pieces under extreme conditions. Caliburn extends this strategy to overcome a limitation of its conservative decoding algorithm: stringent address validation minimizes misassignments but may reject too many highly erroneous sequences for complete archive reconstruction. Noteworthy, Caliburn does not rely on proof-of-work for routine decoding. Its default decoder is sufficient to handle most error conditions. Proof-of-work is enabled only as an optional fallback when conventional decoding fails to recover enough sequences. Although its computational cost limits routine use at the gigabyte scale, this approach trades computing power for higher decoding recall, enabling the Reed–Solomon outer code to recover heavily damaged archives as computing power improves.

This work is a pure codec study. DNA synthesis is an integral part of DNA storage and imposes constraints on codec design. However, our focus is to stress-test the codec’s data-recovery capabilities under challenging error conditions, rather than to evaluate the performance of a particular DNA synthesis workflow under moderate conditions. As DNA synthesis technologies continue to mature ^25^, developing capable codecs is as essential to DNA storage as further advances in DNA synthesis technologies ^26^.

Overall, our findings highlight the importance of address-prioritized UEP for large-scale DNA data storage. As archive size grows from kilobytes to gigabytes, the expanding address space and high-noise error tail turn even rare address misassignments into a primary barrier to lossless reconstruction. By coupling stringent inner-code address validation with package-level outer-code recovery, Caliburn prevents address misassignments from overwhelming the outer code and establishes a general design principle for scalable, reliable DNA archival storage.

## Methods

### Encoding algorithm of Caliburn

As illustrated in **Figure 3a**, the Caliburn encoding workflow consists of three main steps: archive partitioning, outer-code error protection and inner-code DNA transcoding. The Caliburn encoder first partitions the archive into packages, each containing a fixed number of data segments. A Reed–Solomon (RS) code is then applied to each package to generate supplemental error-correction code (ECC) segments. These segments serve as the outer code and provide additional error correction when needed. Data segments and ECC segments share the same addressing scheme. For simplicity, we use the term “data segment” to refer to both types of segments throughout the encoding procedure.

Before transcoding, the Caliburn encoder organizes each data segment into a binary stream. In addition to the address and payload, hash bits are incorporated into this stream. The hash function here is used solely to generate lightweight digests and is not intended to provide cryptographic security. Let *A* denote the address and *P* denote the payload. Two hash values, *H_A_* and *H_P_*, are calculated as follows: *H_A_* = *hash(A)* and *H_P_* = *hash(A, P)*. The binary stream is then organized as [*A*, *H_A_*, *P*, *H_P_*]. When the lengths of *H_A_* and *H_P_* exceed a predefined threshold, *A* and *P* can be represented as follows: *A* = [*A*_0_, *A*_1_, …, *A*_k_] and *P* = [*P*_0_, *P*_1_, …, *P*_l_]. In this case, intermediate hash values are calculated after each *A_i_* or *P_j_*. For the address, *H_Ai_* = *hash(A_0_, A_1_, …, A_i_)*, where *0 ≤ i ≤ k*. For the payload, *H_Pj_* = *hash(A, P_0_, P_1_, …, P_j_)*, where *0 ≤ j ≤ l*. The resulting binary stream is organized as [*A_0_*, *H_A0_*, *A_1_*, *H_A1_*, …, *A_k_*, *H_Ak_*, *P_0_*, *H_P0_*, *P_1_*, *H_P1_*, …, *P_l_*, *H_Pl_*], as shown in **Supplementary Figure 1**.

Next, each bit in the binary stream is mapped to a nucleotide according to the Caliburn reference table. A different reference table is used at each position in the binary stream. As shown in **Figure 3a**, all previously encoded bits serve as the seed (or nil if no bits have been encoded). To help distinguish competing paths during decoding, the reference-table index *k* (an integer from 0 to 3) is deterministically generated from this seed (see **“Decoding algorithm of Caliburn”** for the exact formulation). The nucleotide bases are arranged as *B = [A, C, T, G]*. Given *k*, an input bit of 0 is mapped to *B_k_*, whereas an input bit of 1 is mapped to *B_k+1 (mod 4)_*. For example, when *k* = 3, bit 0 is mapped to *G* and bit 1 is mapped to *A*. This procedure is repeated for each bit in the binary stream. After each bit is encoded, the seed is updated to include the newly encoded bit. The process continues until the entire binary stream is converted into a DNA sequence.

Encoded sequences should satisfy several general biochemical constraints ^27^, including GC content, homopolymer length and the absence of undesired motifs. GC content outside the range of 40–60% may promote secondary structure formation ^27^ or lead to uneven sequencing coverage ^28, 29, 30^. Homopolymer runs longer than five bases can reduce Nanopore sequencing accuracy ^31^. Certain DNA motifs may serve as recognition sites for specific enzymes ^32^, potentially leading to unintended DNA cleavage and sequence loss. Therefore, directly converting a binary stream into a random DNA sequence is insufficient. The encoding process should enforce these sequence constraints to ensure reliable DNA storage and readout.

To avoid excessive homopolymer runs and undesired motifs, we adopt a straightforward strategy: a base is disabled whenever its selection would violate either constraint. For example, assume the current Caliburn reference table is *[G, A]* and selecting *A* would extend a homopolymer run beyond the allowed length. Under this circumstance, *A* is disabled. The reference table is updated to *[G, C]* by skipping *A* and selecting the next base according to the order of *[A, C, T, G]*. The default maximum homopolymer length in Caliburn is set to three bases. We also implement a dedicated blacklist of undesired motifs. Whenever either constraint would be violated, the Caliburn reference table is adjusted to avoid the offending base.

To maintain GC content within the range of 40–60%, Caliburn monitors the running GC content during encoding. When the GC content falls below a predefined lower threshold, *A* and *T* are disabled in the current Caliburn reference table. This restricts the next output base to *G* or *C*. When the GC content exceeds a predefined upper threshold, *G* and *C* are disabled to favor *A* and *T*. In this way, the overall GC content can be maintained within the target range.

### Decoding algorithm of Caliburn

**Figure 3b** illustrates the general workflow of Caliburn decoding. The decoding process consists of two stages: inner-code decoding and outer-code decoding. Inner-code decoding operates on noisy DNA sequences to recover the original addresses and payloads. The outer code is used to fill in missing data slots and correct residual decoding mistakes.

Caliburn uses a Reed–Solomon (RS) code as its outer code. The RS code is defined over the finite field GF(2^14^), with each package containing 16,383 sequences. Of these, 12,383 are data sequences and 4,000 are ECC sequences. Therefore, outer-code recovery can be attempted once at least 75.6% of the sequences in a package have been successfully decoded. Meanwhile, address-prioritized UEP is implemented in the inner code. Only decoding results with high confidence are output to prevent address misassignments.

The Caliburn inner-code decoding algorithm is illustrated in **Figure 3c**. It uses a beam search that limits the maximum number of surviving paths. Allowing indels can introduce additional candidate paths during the search, as detailed in **Supplementary Figure 2**. For clarity, we set the path limit to two and the maximum number of correctable indels to zero in the illustration. The search starts at the first position, where the Caliburn reference table maps bit 0 to *A* and bit 1 to *C*. These two choices initiate two candidate paths: the path selecting *A* represents a first bit of 0, whereas the path selecting *C* represents a first bit of 1. At the second position, each path can be extended by either bit 0 or bit 1, resulting in four candidate paths. The decoder then calculates the accumulated edit distance between each candidate path and the input noisy sequence. To limit the search space, only the two paths with the smallest edit distances are retained, while the others are pruned.

During path extension, this two-step reference-table construction uses the most recently encoded bit to make competing paths diverge at the next nucleotide position. After the *n*-th bit has been encoded, the encoded-bit history can be represented as:*S* = [*u*_0_, *u*_1_, …, *u_n_*_−2_, *u_n_*_−1_], where *u_n-1_* is the most recently encoded bit. We write it as *b*, and temporarily set this position in *S* to zero. This yields: *S̃* = [*u*_0_, *u*_1_, …, *u_n_*_−2_, 0]. A base random number *k_0_* is deterministically generated by: *k*_0_ = *random*(*S̃*) ∈ {0,1,2,3}, and the final reference table random number is calculated as: *k* = (*k*_0_ + 2*b*) *mod* 4. Using the cyclic nucleotide order *B = [A, C, T, G]*, the reference table for the next bit can be written as:

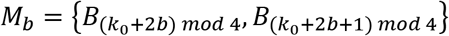

Thus, two paths sharing the prefix [*u*_0_, *u*_1_, …, *u_n_*_−2_] but differing in *b* will share the same base random number *k_0_*. However, their reference table indices *k* differ by two modulo four. The reference tables *M_0_* and *M_1_* satisfy:

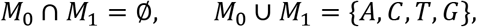

For example, when *k_0_=*0, the reference tables are *[A, C]* for *b*=0 and *[T, G]* for *b*=1. Therefore, an observed nucleotide at this position can match a candidate nucleotide from only one of these paths. This design provides local evidence for distinguishing the correct path during the search.

Once the surviving paths have traversed all address bits, the search proceeds to the corresponding hash region. According to the Methods section “**Encoding algorithm of Caliburn**”, *H_A_* = *hash(A)*. This means that once a candidate path has traversed all address bits, its corresponding hash bits can be calculated. Thus, the subsequent choices become deterministic for each path. As illustrated in **Figure 3c**, a path with an incorrect address will produce incorrect hash bits. Its predicted hash bases are likely to mismatch the corresponding region of the input noisy sequence. This mismatch causes the path’s edit distance to increase rapidly. The incorrect path then loses its advantage in subsequent searches and is quickly pruned. Once all surviving paths converge on the same address, the decoder can determine it as the address of the input noisy sequence.

Once the address has been determined, the surviving paths continue to compete until all bits have been decoded. In addition to the limit on the number of surviving paths, the decoder applies an edit distance threshold for early rejection. A path is pruned early if its accumulated edit distance exceeds that of the optimal path by at least this threshold. In **Figure 3c**, the threshold is set to 3. For example, if the optimal path has an edit distance of 1, any path with an edit distance of 4 or greater is rejected early. In addition, any path whose accumulated edit distance exceeds a permissive hard upper bound (e.g., 5 in **Figure 3c**) is pruned as an unreliable candidate.

By default, up to 100 candidate paths are allowed to participate in the search. Typically, only one path is expected to win this race and be output as the decoding result. However, if multiple paths survive until the end, the Caliburn decoder performs an additional check. If these paths disagree on the address, in accordance with the address-prioritized UEP principle, all of them are classified as low-confidence candidates and rejected. In contrast, if the surviving paths agree on the address but differ in the payload, the candidate with the lowest edit distance is selected as the decoding result. This allows the outer code to correct any remaining payload mistakes.

### Implementation of proof-of-work in Caliburn codec

In principle, the stringent competition among candidate paths in the Caliburn decoding algorithm ensures that only high-confidence results survive the search. However, in heavily damaged sequences, several consecutive base errors may cause the correct path to accumulate edit distance rapidly. The decoder may then prune the correct path prematurely. As a result, the proportion of recovered data segments may fall below the threshold required for outer-code recovery (**Figure 6a**). Consequently, the outer code may be unable to reconstruct the original archive.

To increase the proportion of recovered data segments, Caliburn supports a proof-of-work strategy. For sequences that fail to produce a confident output, Caliburn allows a larger number of candidate paths to compete simultaneously during decoding. The early-pruning threshold is also increased to retain paths that would otherwise be pruned. These relaxed pruning criteria increase the likelihood that the correct path survives the search. In this way, Caliburn trades additional computing power for higher recall. The maximum number of competing paths is gradually increased until sufficient data segments have been recovered for outer-code reconstruction.

### Caliburn-S for small archives

For gigabyte-scale archives, explicitly encoding address bits is necessary to enable address-prioritized UEP. However, address encoding can consume about 30 bits of the encoding budget. This overhead reduces the information density and limits the amount of information that can be stored in a given number of DNA molecules.

However, such stringent address protection may be unnecessary for small archives. For archives below 20 KB, decoding throughput and runtime are not limiting factors. The entire archive is typically encoded as a single package, and occasional address misassignments remain confined to that package. As a result, address recovery is less challenging. Consistent with this observation, small archives can tolerate higher address-misassignment rates, as shown in **Figure 2c, 2e and 2g**.

These observations motivated a more aggressive strategy. For archives below 20 KB, Caliburn-S omits address bits from the encoded sequence and allocates the freed bit budget to the payload. As shown in **Supplementary Figure 3**, the address is treated as already encoded and included in the initial seed. The decoding algorithm of Caliburn-S remains the same as that of Caliburn, but it initializes one candidate path for each possible address. This comes at the cost of increased computing power, but provides higher information density while maintaining comparable error-correction performance for small archives.

## Data Availability

All other data supporting the findings of this study are available in the main text, provided in the Supplementary Information. Source data are provided with this paper.

## Code Availability

The code used to develop the model, perform the analyses and generate results in this study is publicly available and has been deposited in the GitHub repository at https://github.com/HKU-BAL/Caliburn, under the BSD 3-Clause license.

## Acknowledgments

R.L. was supported by Hong Kong Research Grants Council GRF (17212626), Hong Kong Innovation and Technology Commission MHKTCFS (GHP/547/25GD), China NSFC Excellent Young Scientist Fund (32622025), and the URC fund at HKU.

## Author Contributions

Conceptualization: J. Z., R. L. Methodology: J. Z., R. L. Investigation: J. Z. Software: J. Z. Visualization: J. Z., Q. M. Validation: J. Z. Supervision: R. L. Writing—original draft: J. Z., Z. Z., R. L. Writing—review & editing: J. Z., Z. Z., R. L., X. Y., C. L., L. C., Y. Z., D. T., M. H. All authors revised the manuscript.

## Declaration of interests

The authors declare no competing interests.

## Notes

### Competing Interest Statement

The authors have declared no competing interest.

