## Supplementary Figures 1-3, Table 1, Note 1-4 for "Caliburn codec enables practical gigabyte-scale DNA data storage"



- Supplementary Figures ... 1
  - Supplementary Figure 1. Construction of the Caliburn binary stream with multiple cumulative hash blocks. ... 1
  - Supplementary Figure 2. Candidate-path expansion and pruning with indel constraints in Caliburn decoding ... 2
  - Supplementary Figure 3. Inner-code encoding workflow of Caliburn-S. ... 3
- Supplementary Tables ... 4
  - Supplementary Table 1. Caliburn configurations for 100-, 200- and 300-nucleotide sequences. ... 4
- Supplementary Notes ... 5
  - Supplementary Note 1. Codec configurations for the archive-recovery benchmark. ... 5
    - DNA-Aeon ... 5
    - DNA-fountain ... 5
    - DNA-RS ... 5
    - HEDGES ... 5
    - Gungnir ... 6
    - Caliburn ... 6
  - Supplementary Note 2. Codec configurations for the decoding time and peak memory benchmark. ... 6
  - Supplementary Note 3. Reference parameters for the Caliburn L200 configuration. ... 6
  - Supplementary Note 4. Codec configurations for the maximum error tolerance benchmark. ... 7
- Supplementary References ... 8

### Supplementary Figures

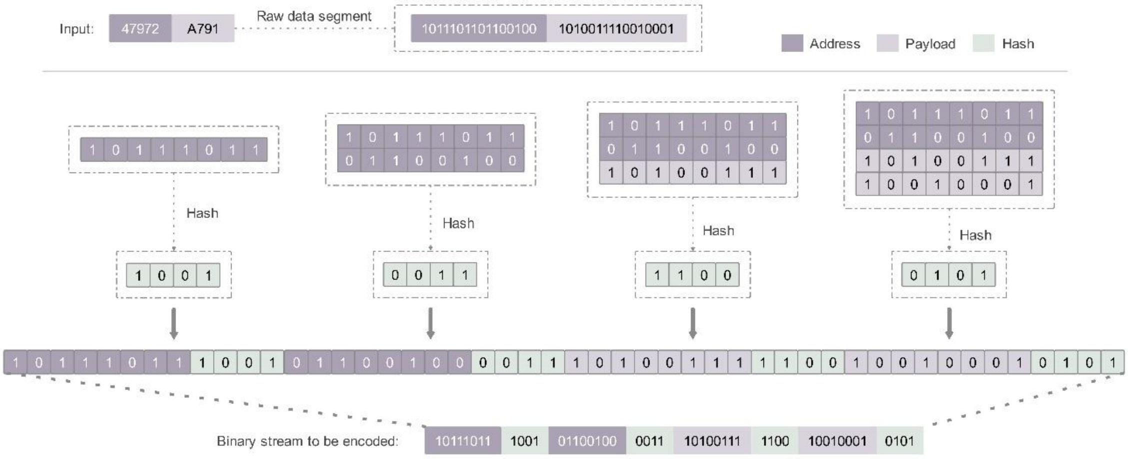


#### Supplementary Figure 1. Construction of the Caliburn binary stream with multiple cumulative hash blocks.

An illustration of the construction of the binary stream before DNA transcoding. The address and payload of each data segment are divided into multiple blocks. A hash block is inserted after each block and is calculated based on all data bits encoded up to that point. Address, payload and hash bits are indicated in dark purple, light purple and green.

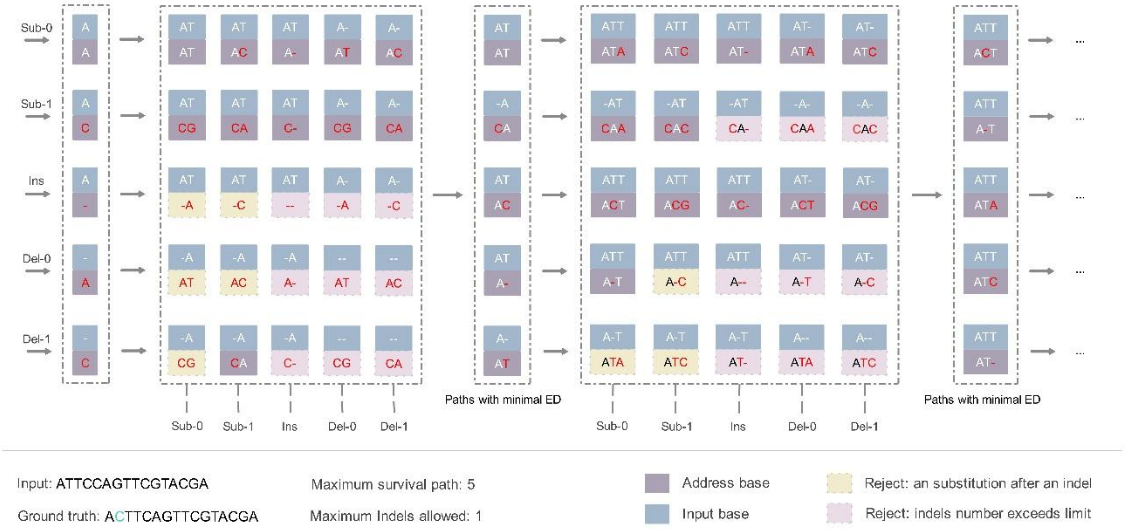


#### Supplementary Figure 2. Candidate-path expansion and pruning with indel constraints in Caliburn decoding.

An illustration of candidate-path expansion during Caliburn inner-code decoding. Each path records the states of both the input sequence and the decoded sequence. At each step, a path is extended to five candidate nodes, including two substitution nodes, one insertion node and two deletion nodes. Paths exceeding the indel limit are pruned (pink). In addition, because a substitution followed by an indel is equivalent to an indel followed by a substitution, paths containing a substitution after an indel are pruned to avoid redundant paths (yellow).

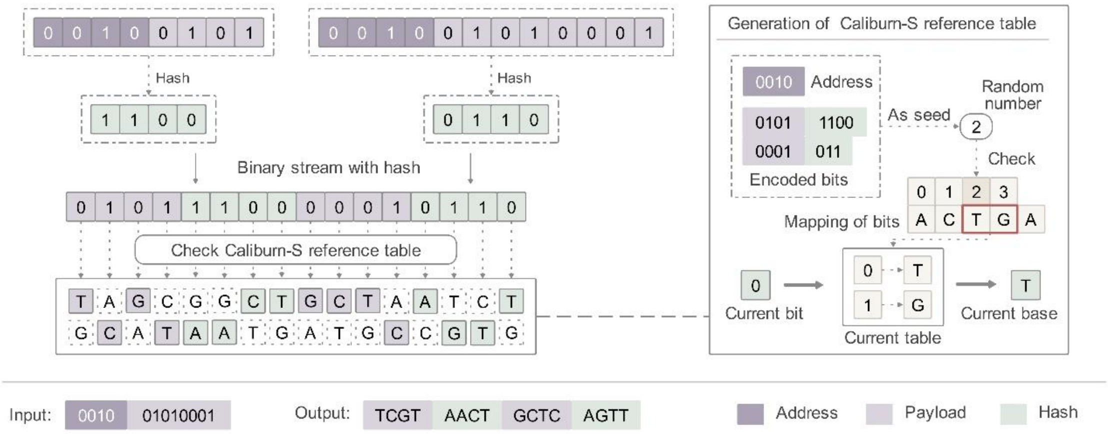


#### Supplementary Figure 3. Inner-code encoding workflow of Caliburn-S.

An illustration of the Caliburn-S inner-code encoding workflow. Unlike standard Caliburn, address bits are omitted from the binary stream and instead used as the initial seed for reference-table generation. The binary stream consists of payload bits interleaved with hash bits, with each hash calculated based on the address and all payload bits encoded up to that point.

### Supplementary Tables

#### Supplementary Table 1. Caliburn configurations for 100-, 200- and 300-nucleotide sequences.

| Preset parameter | L100D42 | L200D42 | L300D42 |
|---|---:|---:|---:|
| Sequence length (nt) | 100 | 200 | 300 |
| Payload per sequence (bits) | 42 | 84 | 126 |
| Net coding density (bits per nucleotide) | 0.42 | 0.42 | 0.42 |
| Maximum homopolymer length (bases) | 3 | 3 | 3 |
| Address length (bits) | 30 | 29 | 28 |
| Outer Reed–Solomon code | Disabled | Disabled | Disabled |
| Maximum number of surviving candidate paths ($H_{max}$) | 30/100 | 30/100 | 30/100 |
| Hard upper bound on accumulated edit distance | 15 | 30 | 45 |
| Number of lowest distinct edit distances retained | 3 | 3 | 3 |
| Maximum total insertions and deletions per candidate path | 2 | 2 | 2 |
| Proof-of-work | Disabled | Disabled | Disabled |
| Theoretical maximum input archive size (GB) | 5.64 | 5.64 | 4.23 |
| Input archive size tested (MB) | 256 | 256 | 256 |
| Number of encoded sequences | 48,761,905 | 24,380,953 | 16,253,969 |

These test-only presets were used to compare decoding performance across sequence lengths using a 256-MB archive. For each preset, decoding was run separately with the maximum number of surviving candidate paths ($H_{max}$) set to 30 and 100.

### Supplementary Notes

#### Supplementary Note 1. Codec configurations for the archive-recovery benchmark.

##### DNA-Aeon

The default parameters in the DNA-Aeon [1] GitHub repository https://github.com/MW55/DNA-Aeon.git were used, with only one modification: the fountain-packet address (seed) was extended from 2 bytes to 4 bytes to support larger files. To maintain the original packet size of 17 bytes and sequence length of 110 nucleotides, the payload size was correspondingly reduced from 14 bytes to 12 bytes. The maximum homopolymer length is 3. With a supplementary-packet rate of 40%, the maximum theoretical input archive size increases from 655.34 KB to 36.81 GB.

##### DNA-fountain

The DNA-fountain [2] parameters were adopted from an existing benchmark [3], using the implementation available at https://github.com/teamerlich/dna-fountain. A 24-byte payload, 4-byte seed, 2-byte Reed–Solomon redundancy, $\alpha = 0.6$, $\delta = 0.1$, and $c = 0.025$ were used, yielding 120-nucleotide sequences. The maximum homopolymer length was set to 3. The 32-bit seed space provides a theoretical maximum input size of 64.42 GB, assuming that all generated sequences pass screening.

##### DNA-RS

The DNA-RS [4] implementation was obtained from the GitHub repository https://github.com/reinhardh/dna_rs_coding. The default 126-nucleotide DNA-RS configuration used an inner Reed–Solomon code of $(N,K)=(42,39)$ and an outer Reed–Solomon code of $(n,k)=(16,383,10,977)$. Each encoded sequence carried a 24-bit index, 210 bits of outer-code symbols (15 symbols of 14 bits each), and 18 bits of inner-code parity. The outer code added 49.25% redundancy relative to the number of data sequences. The maximum homopolymer length was set to 3. The 24-bit index accommodated 1,024 complete outer-code blocks, yielding a theoretical maximum input archive size of 295.06 MB after accounting for file-length metadata and byte packing.

##### HEDGES

The HEDGES [5] implementation was obtained from the GitHub repository https://github.com/whpress/hedges. The encoding parameters were based on the 110-nucleotide configuration reported by Gimpel et al. [3]. The maximum homopolymer length was set to 3. Each strand carried a 4-byte address and a 2-byte payload. The original demonstration decoder assumed that the input strands were already in packet order and placed each decoded payload according to that order. The modified decoder uses the address recovered from each strand to determine where to place its payload. The theoretical maximum input archive size was 7.51 GB.

##### Gungnir

Gungnir configuration. The Gungnir [6] implementation was obtained from the GitHub repository https://github.com/HKU-BAL/Gungnir. The encoder was configured for 0.5 bits per base and a sequence length of 100 nucleotides. The maximum homopolymer length was set to 3. No maximum input archive size was specified. Decoding used four rounds, with $W_{max}$ values of 100,000, 1,000,000, 5,000,000, and 20,000,000 and corresponding maximum edit distances $ED_{max}$ of 20, 20, 21, and 21. Each of the first two rounds was repeated three times.

##### Caliburn

Caliburn was developed in this work, and the implementation is available in the GitHub repository https://github.com/HKU-BAL/Caliburn. The *L110D29* preset was used to encode 110-nucleotide sequences with homopolymer runs limited to 3 bases. The outer code was a Reed–Solomon code over $GF(2^{14})$ with $(N,K)=(16,383,12,383)$, giving 4,000 supplemental sequences per package. During inner-code decoding, the limit on the number of surviving candidate paths ($H_{max}$) was set to 100, the hard upper bound on accumulated edit distance was set to 20, and each path was allowed at most two insertions and deletions in total. The optional proof-of-work strategy was disabled. The theoretical maximum input archive size was 4.26 GB.

#### Supplementary Note 2. Codec configurations for the decoding time and peak memory benchmark.

The benchmark used a randomly generated 4-KB archive with an overall error rate of 5% (0.1% insertions, 0.1% deletions, and 4.8% substitutions) under both the random and per-seq-random error profiles. Gungnir and Caliburn used the configurations described in **Supplementary Note 1**. HEDGES and DNA-Aeon used the default settings in their respective GitHub repositories, with sequence lengths retained at 300 and 110 nucleotides. The only change to these defaults was to set the maximum homopolymer run length for HEDGES to three bases, ensuring a common limit across all four codecs.

#### Supplementary Note 3. Reference parameters for the Caliburn L200 configuration.

The Caliburn *L200D50* preset used 200-nucleotide sequences and homopolymer runs limited to three bases. Each sequence carried a 28-bit address and a 112-bit payload. The Reed–Solomon outer code operated over $GF(2^{14})$ with $(N,K)=(16,383,14,628)$, yielding 1,755 supplemental sequences per full package.

The inner-code decoder allowed at most two insertions and deletions in total per candidate path. With proof-of-work enabled, decoding proceeded in four rounds. The limits on the number of surviving paths $H_{max}$ were 30, 100, 500, and 2,000, with corresponding hard upper bounds on accumulated edit distance of 20, 20, 30, and 40. At each decoding step, a candidate path could survive only if its accumulated edit distance was among the two lowest distinct values in the first round or the three lowest distinct values in any later round.

### Supplementary Note 4. Codec configurations for the maximum error tolerance benchmark.

DNA-Aeon and HEDGES used the configurations described in **Supplementary Note 2**, and Gungnir used the configuration described in **Supplementary Note 1**. The 42-nucleotide DNA-RS configuration was taken from its GitHub repository and used an inner Reed–Solomon code with $N = 14$ and $K = 11$, and three outer-code symbols per sequence. The DNA-fountain configuration was adapted from the low-density setting of a previously published in silico benchmark [3]. A 32-byte payload, 4-byte seed, 2-byte Reed–Solomon redundancy, $\alpha = 2.35$, $\delta = 0.1$, and $c = 0.025$ were used. The only modification was to reduce the maximum homopolymer run length from four to three bases.

Caliburn-S used the *L100D50SmallArchiveFor16KBLowIndel* preset from the Caliburn implementation. This preset was tailored to 16-KB archives. Each 100-nucleotide sequence carried a 56-bit payload, with the address embedded in the initial seed. The Reed–Solomon outer code added 274 ECC sequences. The inner-code decoder allowed at most one insertion or deletion per candidate path. With proof-of-work enabled, the decoder was configured for eight rounds, with *Hmax* values of 10,000, 30,000, 100,000, 300,000, 1,000,000, 3,000,000, 10,000,000, and 30,000,000. The corresponding hard upper bounds on accumulated edit distance were 20, 25, 25, 26, 26, 27, 27, and 28. During paths pruning, the decoder retained paths from at most the three lowest distinct accumulated edit distances in round 1, four in rounds 2 and 3, and five in rounds 4–8.
